# PredIDR3: A new output-encoding scheme and abundant negative source provide more information for deep learning-based protein intrinsic disorder prediction

**DOI:** 10.64898/2026.09.01.748564

**Authors:** Kun-Sop Han, Kyong-Min Hwang, O Sung-Myong, Su-Jin Kim, Pyong-Zu Ri, Mun-Myong Choe

## Abstract

Many computational methods to predict intrinsic disordered regions (IDRs) in proteins have been developed and their performances are blindly evaluated in community-driven assessment, Critical Assessment of protein Intrinsic Disorder (CAID). In this study, we developed PredIDR3 series, an updated version of PredIDR2 tested in CAID3 to accurately predict IDRs from protein sequences. It includes two methods depending on ensemble way. The performances of PredIDR3 series (AUC_ROC=0.953) are remarkably better than our previous PredIDR2 (AUC_ROC=0.936) on Disorder-PDB dataset of CAID3, which is thought to be mainly attributed to the use of more information for intrinsic disorder prediction based on deep convolutional neural network. In details, we introduced a new output-encoding scheme permitting a large sliding window (size=91) for the first time and extracted negative samples of the training set from non-IDRs of both PDB and DisProt databases, allowing to use more information for prediction of intrinsic disorder. PredIDR3 achieved comparable performance to the top-ranking methods of CAID3 in all criteria measured. PredIDR3 can be freely used through the CAID Prediction Portal available at https://caid.idpcentral.org/portal or downloaded as a Singularity container from https://biocomputingup.it/shared/caid-predictors/.

## 1. Introduction

The large-scale structural models produced by AlphaFold2^1^ show that disorder might be more widespread in proteomes than we previously thought, which opens up new avenues for investigating the less-explored intrinsic disordered regions of the proteome^2^.

Intrinsically disordered proteins (IDPs) and intrinsically disordered regions (IDRs) are proteins and regions lacking a fixed, three-dimensional structures, which are widely existed in all domains of life^3^. They exhibit an ensemble of heterogeneous conformations with diverse functions and properties^4^. For the last a few decades, an increase in evidence have been observed to show that IDPs and IDRs are involved in diverse essential biological processes^5,6^, and molecular functions^6,7^. A few diseases including Alzheimer’s^8^, Parkinson’s^9^ and cancer^10^ have been demonstrated to be closely related to IDRs, from which they are considered as promising targets for drug design^11,12^.

Despite their importance and potential applications, there are only thousands of IDRs annotated experimentally because of difficulties in direct measurement of their dynamic behavior^4^.

Since only thousands of IDRs were characterized experimentally, computational methods that predict IDRs from protein sequences have been developed for the purpose to identify and investigate IDRs^13-16^. These computational methods were applied for analyzing prevalence and functions of intrinsic disorder at large proteome scale^17-21^. Community-driven assessments were organized to objectively evaluate predictive performances of disorder predictors: CASP (Critical Assessment of protein Structure Prediction) and more recently CAID (Critical Assessment of protein Intrinsic Disorder). The community assessment was run in a sub-category of CASP5 firstly^22^ and continued until CASP10^23^. Following CASP10, another community-driven assessment CAID was established in 2018 to address the troubles of intrinsic disorder prediction^24-26^. This biennial experiment focuses on the identification of IDR position within protein sequence, binding site and linker position in IDRs. DisProt database^4^ provides the reference sets to assess the performance of the prediction methods in CAID experiments.

The CAID community creates the CAID prediction portal^27^ that allows to execute all CAID predictors on any protein sequence, providing users with a convenient environment to compare prediction results from different methods and obtain a consensus prediction.

Diverse approaches were applied to predict IDRs: energy-based methods^28-29^ and machine learning techniques^30-31^. With the rapid development of machine learning techniques, many machine learning-based IDR predictors have been proposed. In machine learning-based models, information from a sliding window is usually input into traditional machine learning models including logical regression (LR), support vector machine (SVM), fully connected neural network and deep convolutional neural network, and the final model which outputs the tendency of each residue to be disordered is obtained by training with a large number of positive and negative samples. In general, the size of sliding window is not large and one neuron is used to describe the state of the target residue. For example, the intrinsic disorder predictors flDPnn^32^, PredIDR^33^ and PredIDR2^34^ use the sliding window of size 15, and FoldUnfold^35^ the size 11 to predict intrinsic disorder. DFLpred^36^ uses the sliding window of size 17 to predict disordered flexible linker and flDPnn^32^ the size 11 for predicting the binding sites.

PredIDR2^34^, our previous version, uses deep convolutional neural network to predict IDRs. It consists of four sets of a two-dimensional (2D) convolutional layer followed by a batch normalization layer, one fully connected layer with ReLU activation and one fully connected layer with sigmoid activation. PredIDR2 series contain four different IDR prediction methods according to the input features and the producing modes of negative samples. They extracts the positive samples from the IDRs of both PDB and DisProt databases and the negatives from the non-IDRs of only the PDB database. The sliding window of size 15 was used to describe each residue and one neuron to predict the state (disorder/order) of the residue. They employ sequence profile from multiple sequence alignment, the predicted eight-state secondary structure and 20-class solvent accessibility as input features of the neural network. Three methods of PredIDR2 series were demonstrated to belong to the top 10 ranking ones for Disorder-PDB dataset of CAID3, AUC_ROC values of which are 0.936, 0.936 and 0.934, respectively, for the dataset^26^.

Although the sliding window methods including flDPnn, PredIDR and PredIDR2 have achieved good predictive performance in CAID experiments^25-26^, they consider only the dependence between local residues, and do not utilize interdependence between distant residues.

In this paper, we developed PredIDR3 series, an updated version of PredIDR2 tested in CAID3. Unlike PredIDR2 where the negative samples were extracted from only the non-IDRs of PDB database, it extracts the negatives from the non-IDRs of both PDB and DisProt databases. Also, the new version introduces a new output-encoding scheme permitting a large sliding window. In the following, we firstly examined the influence of negative sample composition on the performance, and then demonstarted the advantage of the new output-encoding scheme. Also, we compared PredIDR3 with our previous versions and with the other state-of-the-art IDR prediction methods participating in CAID3.

## 2. Materials and methods

### 2.1. Datasets

We started with four individual datasets to make a training, validation and testing sets: the Protein Data Bank (PDB)^37^, Database of Protein Disorder (DisProt)^4^, CAID2^25^ and CAID3^26^ datasets (Table 1).

**Table 1.** The datasets used in this study.

| Dataset | No. of proteins before CD-HIT | No. of the removed proteins | No. of proteins after CD-HIT |
|---|---|---|---|
| PDB | 5,997 | 653 | 5,344 |
| DisProt2512 | 2,562 | 607 | 1,955 |
| CAID2 | 348 | 77 | 271 |
| CAID3 | 319 | 0 | 319 |
| Total | 9,226 | 1,337 | 7,889 |

5,997 PDB chains were extracted from the PDB database (August 09, 2019), which have sequence identity less than 25% among them, are longer than 50 residues and have at least one IDR segment of at least four consecutive disordered residues (missing residues). These 5,997 PDB chains were already used for our previous versions PredIDR^33^ and PredIDR2^34^. The CAID2 and CAID3 datasets contains 348 and 319 sequences, respectively, which were used as targets in the CAID2^25^ and CAID3^26^ experiments, respectively. The CAID2 and CAID3 target sequences were removed from total 3,177 sequences of the DisProt database (DisProt release 2025_12, called DisProt2512 in this paper), resulting in the remaining 2,562 DisProt sequences.

Next, we clustered 9,226 proteins of four individual datasets using the CD-HIT^38^ algorithm with 25% sequence similarity. We removed the other proteins (not CAID3 proteins) that are in clusters that include any of the CAID3 proteins which would be used as the testing set.

As you can see in Table 1, 653, 607 and 77 sequences were removed from the PDB, DisProt2512 and CAID2 datasets, respectively. The combined set of the remaining PDB and DisProt2512 datasets includes 7,299(=5,344+1,955) proteins, which were used to make the training set. The remaining 271 CAID2 proteins was used as the validation set and 319 CAID3 proteins as the testing set.

Table 2 shows the details of the training, validation and testing set. As shown in Table 2, 7,299 sequences to be used for making the training set contain 308,476 disordered residues, 110,143 (35.70%) of which are from the 5,344 PDB chains and 198,333 (64.30%)of which are from 1,955 DisProt2512 sequences. These 308,476 disordered residues were used as positive samples of the training set. We randomly chose 308,476 residues from 2,229,025 non-IDR residues (residues other than disordered one), which were used as negative samples. Finally, the training set consists of 616,952 residues (308,476 positives plus 308,476 negatives).

**Table 2.** Details of the training, validation and testing sets.

| Dataset |  | No. of proteins | No. of IDRs | No. of total residues | No. of disordered residues (percentage) | No. of ordered residues (percentage) | No. of excluded residues (percentage) |
|---|---|---|---|---|---|---|---|
| Training | PDB | 5,344 | 8,643 | 1,459,634 | 110,143<br>(7.55%) | 1,349,491<br>(92.45%) | 0<br>(0%) |
|  | DisProt2512 | 1,955 | 2,892 | 1,077,867 | 198,333<br>(18.40%) | 879,534<sup>*</sup><br>(81.60%) | 0<br>(0%) |
|  | Total | 7,299 | 11,535 | 2,537,501 | 308,476<br>(12.16%) | 2,229,025<sup>*</sup><br>(87.84%) | 0<br>(0%) |
|  | Complete training set | - | 11,535 | 616,952 | 308,476<br>(50%) | 308,476<sup>*</sup><br>(50%) | 0<br>(0%) |
| Validation | CAID2-Disorder-PDB | 271 | 401 | 225,686 | 29,493<br>(13.07%) | 75,912<br>(33.64) | 120,281<br>(53.29%) |
| Testing | CAID3-Disorder-PDB | 319 | 455 | 160,422 | 31,401<br>(19.57%) | 67,838<br>(42.29%) | 61,183<br>(38.14%) |

\*: This may not be ordered because DisProt database only includes annotation on disorder position rather than order one. Therefore, non-IDRs in DisProt database may not mean “ordered regions.”

Of 225,686 residues of 271 CAID2 chains, 29,493 (13.07%) are positives, 75,912 (33.64%) are negatives and 120,281 (53.29%) are excluded, constituting the validation set (called CAID2-Disorder-PDB in this paper).

During CAID3 experiment, all IDR predictors were evaluated on the Disorder-PDB dataset (downloadable at https://caid.idpcentral.org/challenge/results) of CAID3^26^, which constitute a testing set called CAID3-Disorder-PDB in this study. The dataset contains 160,422 residues and 455 disordered regions in 319 chains (Table 2). Of 160,422 residues, 31,401 (19.57 %) are positives, 67,838 (42.29 %) are negatives and 61,183 (38.14 %) are excluded.

### 2.2 Input features

PredIDR3 uses the same input features as our previous versions^33,34^: sequence profile, eight-state secondary structure and 20-class solvent accessibility. Eight-state secondary structure (H, G, E, B, C, T, S and I) and 20-class solvent accessibility were predicted by SCRATCH 1.2^39^(Fig. 1).

**Fig. 1.**
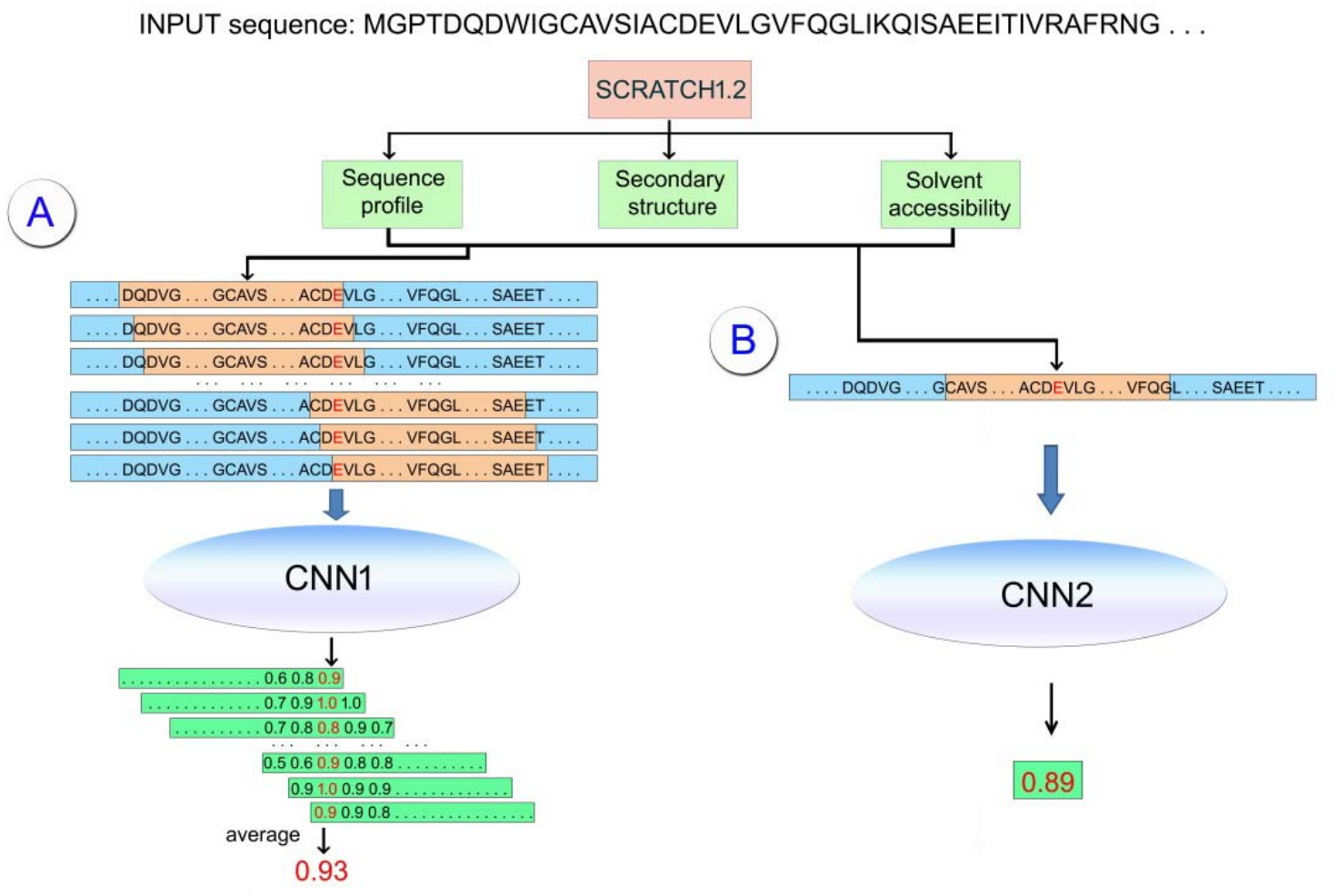
Comparison of two output-encoding schemes. A: new output-encoding scheme. In the new output-encoding scheme that W neurons are in the last fully-connected layer, a W-dimensional output vector was produced, making it more complicated to obtain the probability of a target residue (amino acid E labeled with red color in the sliding windows (weak brown colour) in the upper part of Fig. 1A) to be disordered. In fact, the predicted disorder probabilities (decimal numbers labeled with red color in the output vectors in the lower part) of the targeted residue were found in several output vectors and therefore the probability can be obtained by averaging the predictions corresponding to the targeted residue in the several output vectors. In this example, the predicted disorder probability of the target residue (amino acid E) is 0.93. B: the traditional output-encoding scheme. In the traditional scheme, only one number to indicate the state (disorder or order) of the central residue (amino acid E labeled with red color) of the sliding window (weak brown colour) is an output corresponding to the sliding window. In this example, the predicted disorder probability of the target residue (amino acid E) is 0.89.

Unlike our previous versions^33,34^ in which multiple sequence alignment was obtained through the search against UniRef50 database and then sequence profile was produced from it by ourselves, the new version uses sequence profile produced by SCRATCH1.2. For this, we renewed an original “SCRATCH-1D_predictions.pl” in the “lib” folder of SCRATCH1.2 package so as to save sequence profile. Then we replaced the original file with the renewed one after installing the SCRATCH1.2 package. This enables us to save lots of load consumed for making sequence profile as well as reduce prediction time of PredIDR3.

### 2.3 Encoding scheme

The way in which input features are encoded is similar to our previous versions^33,34^: the sliding window way. That is, all features in the sliding window were combined to form an input tensor. The size of the vector for each position in the window is 31, consisting of 20 values (provided by sequence profile), eight-dimensional vector for eight-state secondary structure, one value for 20-class solvent accessibility and 2 values indicating whether the position is outside the sequence boundaries, i.e. before N-terminus or after C-terminus. When the window size is W, the size of the input tensor is W×31.

We compared two output-encoding schemes in this study (Fig. 1). In the traditional scheme (Fig. 1B) like our previous versions^33,34^ and other predictors^32,35,36^, only one number to indicate the state (disorder or order) of the central residue (amino acid E labeled with red color) is an output corresponding to the sliding window (weak brown colour). The output is 1 if the central residue is disordered and 0 otherwise.

We introduced a new output-encoding scheme in this study (Fig. 1A). In the new scheme, a vector (labeled with green color in the lower part of Fig. 1A) indicating the states of all residues in the window is an output corresponding to the sliding window (weak brown colour). Therefore, the dimension of the vector is the same as the sliding window size W. The first element of the W-dimensional vector indicates the state (1 or 0) of the first residue of the sliding window, the second element corresponds to the state of the second residue, and so on.

### 2.4 Convolutional neural network employed in PredIDR3

In this study, a two-dimensional (2D) convolutional neural network similar to one in PredIDR2^34^ was employed to score the sliding window centered on a given residue. That is, it contains an input layer, four sets of a 2D convolutional layer (ReLU activation) followed by a batch normalization layer, one fully connected layer with ReLU activation and one fully connected layer with sigmoid activation (Fig. 2).

**Fig. 2.**
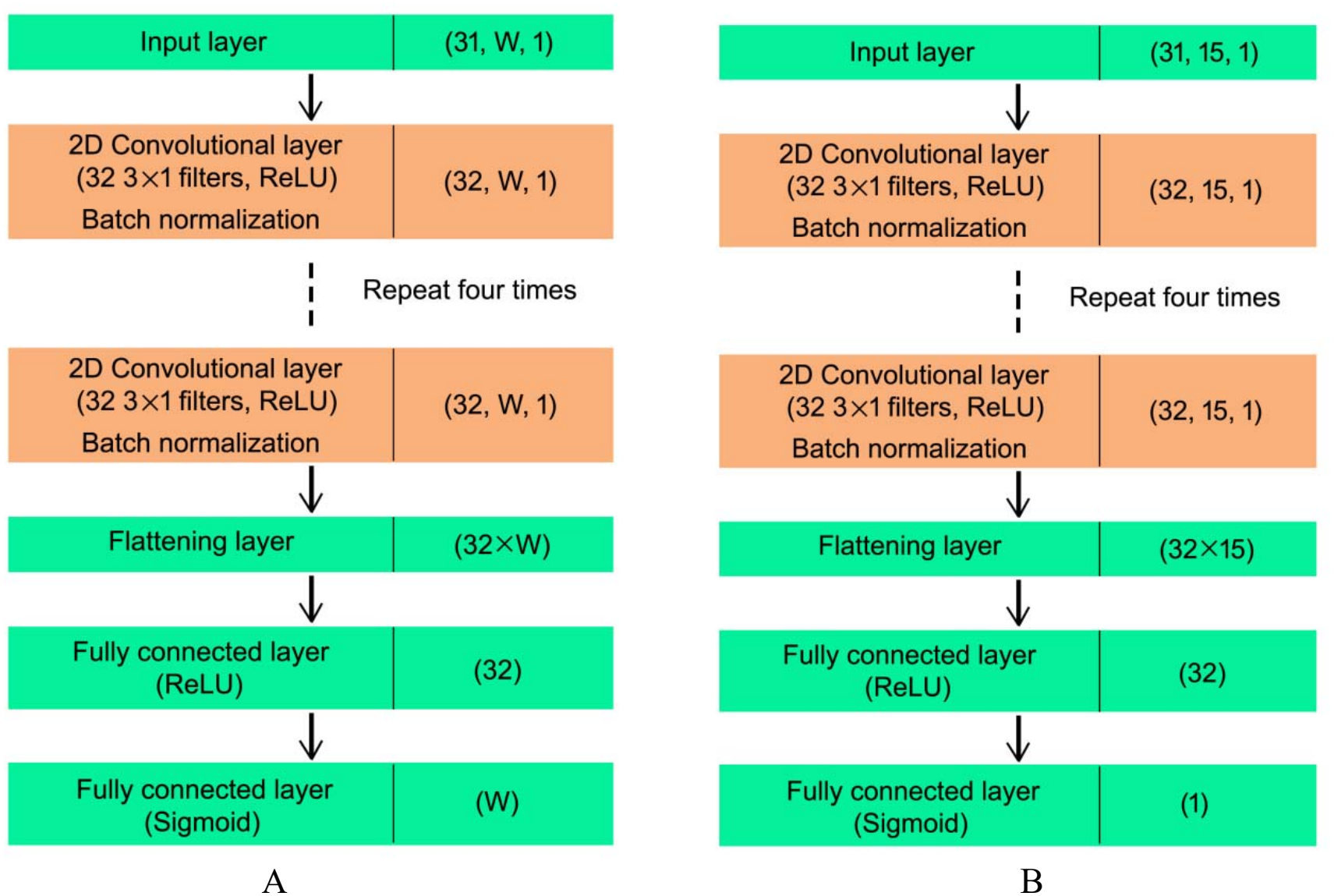
The 2D convolutional neural networks: A) CNN1: a new convolutional neural network employed in PredIDR3 and B) CNN2: the old one employed in PredIDR2. *The values in brackets of the right column indicate the dimensionality of the output of each layer. The order of the three values is: (number of channels, height, and width)*.

One thing we would like to emphasize is that the numbers of neurons in the last fully-connected layer are different in the two output-encoding schemes. That is, there is only one neuron in the last fully-connected layer in the traditional scheme in which only the status of the centered residue of the sliding window is predicted (Fig. 2B) while W neurons are included in the last fully-connected layer in the new output-encoding scheme in which the states of all residues in the sliding window are predicted (Fig. 2A).

As mentioned in Method 2.3, the size of input tensor is W×31. In this study, we didn’t define this input tensor as an image of size (1, W, 31) but as an image of size (31, W, 1), where the order of three values in the brackets is the number of channels, height, and width. In both networks, the filters of the size 3×1 were used in the 2D convolutional layers because the height and width of the input feature are W (or 15) and 1, respectively.

The both network models were trained using the Adam algorithm^40^ in which the parameters of the network are updated by minimizing the mean squared error (mse) loss function. The learning rate was 0.01 and the minibatch size was 128.

Now, let’s discuss how to obtain probability of a target residue to be disordered. In the traditional output-encoding scheme that the last fully-connected layer includes only one neuron, only one number was produced, which just indicates the probability of the central residue to be disordered. In the example of Fig. 1B, the predicted disorder probability of the target residue (amino acid E) is 0.89.

In the new output-encoding scheme that the last fully-connected layer includes W neurons, however, a W-dimensional output vector was produced (Fig. 1A), making it more complicated to obtain the probability of a target residue (amino acid E labeled with red color in the sliding windows in the upper part of Fig. 1A) to be disordered. In fact, the predicted disorder probabilities (decimal numbers labeled with red color in the output vectors in the lower part of Fig. 1A) of the targeted residue are found in several output vectors and therefore we obtained the probability by averaging the predictions corresponding to the targeted residue in the several output vectors. For instance, for the targeted residues in the middle part of a sequence (in the range from (W-1)/2+1 to L-(W-1)/2), W predictions were produced and the probability was obtained by averaging these W predictions. However, for the residues at the both ends of the protein sequence (the first (W-1)/2 residues and the last (W-1)/2 residues), the number of predictions was less than W. For instance, as for the first and the last residue, (W-1)/2 predictions were produced and therefore the probability was obtained by averaging these (W-1)/2 predictions. In the example of Fig. 1A, the predicted disorder probability of the target residue (amino acid E) is 0.93.

### 2.5 Ensemble and smoothing

Like our previous studies^33,34^, we applied ensemble and smoothing to develop PredIDR3. For this, we trained the convolutional neural network thirty times, ten top-performing networks were chosen for two purposes: 1) the first purpose was to obtain a model with high Matthews correlation coefficient^34^ (MCC) and 2) the second was to obtain a model with less false positives. For the first purpose, ten top-performing networks were chosen based on MCC on the validation set while for the second purpose, they were chosen considering both big MCC and small false positives on the validation set. Then, they were combined as an ensemble by averaging the predictions from those ten top-performing neural networks. The predictor where ten top-performing networks for ensemble were chosen based on MCC is called PredIDR3_BigMCC and the one based on both big MCC and small false positives is called PredIDR3_Weaker. If there is no special note, PredIDR3 indicates PredIDR3_BigMCC in the paper.

Smoothing processes were different in two output-encoding schemes. In the traditional output-encoding scheme, we smoothed the outputs of the ensemble by averaging the predictions of the sliding window of size 19 centered on the targeted residue as the smoothing with size 19 shows the best performance in our previous study^33^. In the new output-encoding scheme, we did the smoothing process of size 9 only for two residues: the N-terminus and C-terminus residues.

### 2.6 The effect of PDB:DisProt ratio of negative samples

In our previous versions^33,34^, the negative samples of training set were chosen from the non-IDRs (structured regions) of the PDB database.

In this study, however, the negative samples of training set were chosen from the non-IDRs of the DisProt as well as the PDB database. We examined the performance of the prediction models in different PDB:DisProt ratios (100:0, 80:20, 60:40, 50:50, 40:60, 20:80, 0:100) of negative samples. For example, when the ratio of PDB:DisProt is 80:20, 246,781 residues (corresponding to 80% of all 308,476 negative residues) were randomly chosen from 1,349,491 non-IDR residues of PDB dataset and the remaining 61,695 residues (corresponding to 20% of all negative residues) were randomly chosen from 879,534 non-IDR residues of DisProt2512 dataset, resulting in the total 308,476 negative residues (See Table 2).

### 2.7 Evaluation criteria

In addition to four evaluation criteria: the area under the receiver operating characteristic (ROC) curve (AUC_ROC), the area under the precision-recall (PR) curve (AUC_PR), Matthews correlation coefficient (MCC) and average disorder content difference (DC_mae) employed in our previous study^34^, we used F_max_ in this study.

F_max_ represents the maximum point on the precision-recall curve^26^ and DC_mae is average difference between the expected and predicted disorder contents of proteins, reflecting predictors’ ability to estimate the disorder content of a given protein^34^.

## 3. Results and discussion

### 3.1 Effect of PDB:DisProt ratio of negative samples

Table 3 shows the performance of the prediction models in different PDB:DisProt ratios (100:0, 80:20, 60:40, 50:50, 40:60, 20:80, 0:100) using the convolutional neural network similar to our previous version PredIDR2, where the size of sliding window is 11 and the last fully-connected layer has one neuron. Note that ensemble and smoothiing with the size 19 were applied.

**Table 3.**
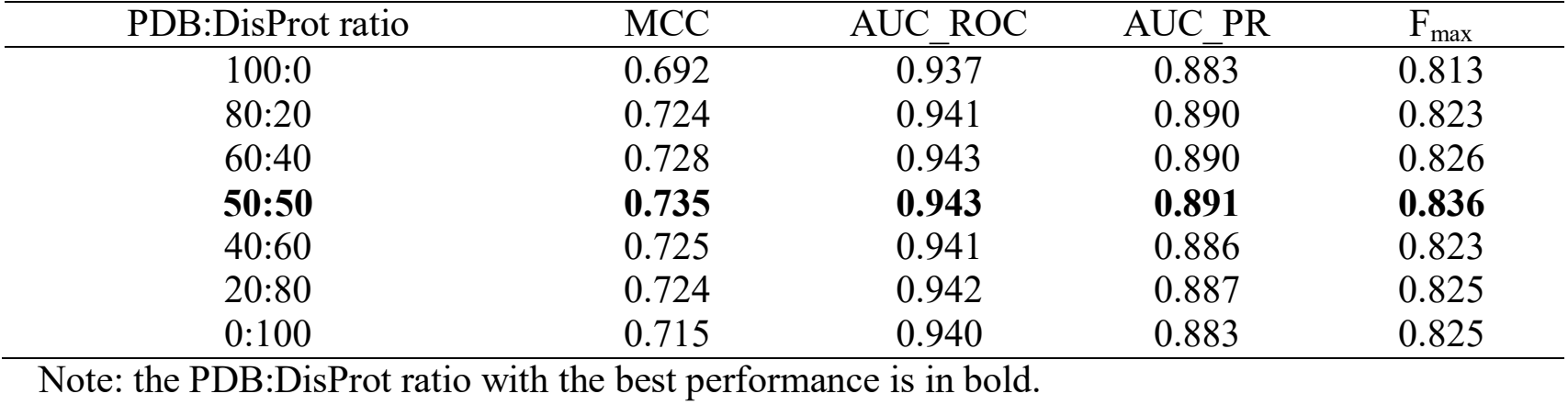
The performance on the testing set in different PDB:DisProt ratios of negative samples.

| PDB:DisProt ratio | MCC | AUC_ROC | AUC_PR | F<sub>max</sub> |
|---|---|---|---|---|
| 100:0 | 0.692 | 0.937 | 0.883 | 0.813 |
| 80:20 | 0.724 | 0.941 | 0.890 | 0.823 |
| 60:40 | 0.728 | 0.943 | 0.890 | 0.826 |
| **50:50** | **0.735** | **0.943** | **0.891** | **0.836** |
| 40:60 | 0.725 | 0.941 | 0.886 | 0.823 |
| 20:80 | 0.724 | 0.942 | 0.887 | 0.825 |
| 0:100 | 0.715 | 0.940 | 0.883 | 0.825 |

Note: the PDB:DisProt ratio with the best performance is in bold.

As you can see in Table 3, despite the use of the same positive samples, the predictive performances are different in the different PDB:DisProt ratios of negative samples, indicating that the composition of the negative samples has a clear influence on the performance of the prediction model.

Also, the better performance of the last row (DisProt alone) than the first one (PDB alone) indicates that the non-IDR residues of DisProt seem to have the properties other than those of PDB and the former as negative samples of the training set is more informative than the latter for prediction of intrinsic disorder.

The fact that the combination cases (80:20, 60:40, 50:50, 40:60, 20:80) in which the negative samples were taken from both DisProt and PDB performs better than the PDB-alone case (100:0) further supports the above conclusion.

The facts that the combination of two databases (80:20, 60:40, 50:50, 40:60, 20:80) performs better than the two alone cases (100:0, 0:100) and the best performance comes from the PDB: DisProt=50:50 case indicate that the combination of two different databases has synergy effect.

From the above results, we concluded that what negative samples of training set is composed of has a substantial effect on prediction of protein intrinsic disorder. And we think that using the non-IDRs of both DisProt and PDB databases as the negative samples of training set is one of the reasons why the PredIDR3 has remarkably better performance than the PredIDR and PredIDR2 which use only the non-IDRs of PDB database as the negative samples of training set.

From the fact that the PDB: DisProt=50:50 has the best performance, we extracted 154,238 (50%) residues from PDB and DisProt2512 datasets respectively to form the total 308,476 residues of the negative samples, in turn combined with the 308,476 residues of positive samples to make a training set composed of 616,952 residues.

### 3.2 Comparison of two output-encoding schemes

As we mentioned before, we conceived a new output-encoding scheme where the same number of neurons as residues in the sliding window are in the last fully connected layer (Fig. 2A). Here, we compared it with the traditional scheme where only one neuron corresponding to central residue is in the last fully connected layer (Fig. 2B).

First, we examined the performance on the testing set in different sizes of sliding windows when the traditional output-encoding scheme is used (The upper panel of Table 4). As you can see in Table 4, when the traditional output-encoding scheme was used, the values of MCC, AUC_ROC and AUC_PR are the biggest at window size 51 and the window size 91 gives the highest F_max_. Taken together, we selected the window size 51, at which MCC, AUC_ROC, AUC_PR and F_max_ are 0.765, 0.949, 0.909 and 0.849, respectively.

**Table 4.** Comparison of two output-encoding schemes.

| Output-encoding scheme | Window size | Number of neurons in output layer | MCC | AUC_ROC | AUC_PR | F<sub>max</sub> |
|---|---|---|---|---|---|---|
| Traditional<br>(smoothing with size 19) | 11 | 1 | 0.735 | 0.943 | 0.891 | 0.836 |
|  | 31 | 1 | 0.748 | 0.947 | 0.901 | 0.845 |
|  | **51** | **1** | **0.765** | **0.949** | **0.909** | **0.849** |
|  | 71 | 1 | 0.761 | 0.949 | 0.907 | 0.848 |
|  | 91 | 1 | 0.758 | 0.947 | 0.908 | 0.850 |
|  | 111 | 1 | 0.755 | 0.948 | 0.903 | 0.844 |
|  | 131 | 1 | 0.752 | 0.946 | 0.904 | 0.843 |
| New<br>(only N- and C-termini are smoothed with size 9) | 11 | 11 | 0.737 | 0.942 | 0.891 | 0.832 |
|  | 31 | 31 | 0.778 | 0.950 | 0.911 | 0.847 |
|  | 51 | 51 | 0.780 | 0.950 | 0.918 | 0.846 |
|  | 71 | 71 | 0.79 | 0.952 | 0.920 | 0.853 |
|  | **91** | **91** | **0.79** | **0.953** | **0.925** | **0.853** |
|  | 111 | 111 | 0.789 | 0.951 | 0.925 | 0.851 |
|  | 131 | 131 | 0.786 | 0.951 | 0.923 | 0.849 |

Note: the window sizes with the best performances are in bold.

Next, we examined the performance on the testing set in different sizes of sliding windows when the new output-encoding scheme was used (The lower panel of Table 4). As shown in Table 4, when the new output-encoding scheme was used, the best performances were observed at the window size 91, at which MCC, AUC_ROC, AUC_PR and F_max_ are 0.790, 0.953, 0.925 and 0.853, respectively.

Let’s make some discussions about comparison of two output-encoding schemes.

What we would like to emphasize firstly is that the performances of two output-encoding schemes are very similar at the window size 11 whereas the new output-encoding scheme performs better than the traditional one in the window sizes more than 11 (Table 4). In general, it is thought that the bigger the window size centered on a target residue, the more information on that residue it possesses. The fact that the two output-encoding schemes performs very similarly at the window size 11 indicates that one neuron is enough for relatively smaller window size with relatively less information on the targeted residue. On the contrary, from the fact that the new output-encoding scheme performs better than the traditional one in the window sizes more than 11, we concluded that one neuron is not sufficient and the more neurons, more logically, the same number of neurons as the size of the sliding window are needed in order to process the relatively more information from the relatively bigger window sizes. In other words, using the same number of neurons as the size of the sliding window are able to precess the relatively more information more efficiently than using one neuron alone.

What we want to mention next is that the optimal window sizes are different in two output-encoding schemes: 51 in the traditional scheme and 91 in the new one (Table 4). As we discussed above, the new output-encoding scheme can process the big information from large window very efficiently because the the same number of neurons as the size of the sliding window are in the last fully connected layer. However, it does not seem that this means that the window size can be increased without limit. Our experiment shows that the windows with sizes more than 91 perform rather worse than the optimal window 91, suggesting that the window size 91 is long enough for predicting protein intrinsic disorder.

According to the above discussion, one neuron is no sufficient for processing the large information from the window sizes more than 11. Despite being insufficient neuron, the optimal window size is 51 in the traditional scheme where only one neuron is in the fully connected layer (Table 4). This seems to be attributed to the point that the big information from the window size 51 will compensate these insufficient processing although one neuron is not able to process such the large information from the window of size 51 very efficiently. That is, the compromise between the more information and insufficieny of information processing seems to make the optimal window size being 51 in the traditional scheme.

Last, the comparison of two output-encoding schemes in their optimal window sizes (Table 4) shows that the new one performs better than the traditional one in all criteria considered, especially in terms of MCC and AUC_PR.

### 3.3 Performance improvements in major upgrade steps

Table 5 shows performances in major upgrade steps of the proposed method. The combined use of PDB and DisProt rather than PDB alone as the negative samples increased MCC, AUC_ROC, AUC_PR and F_max_ by 0.043, 0.006, 0.008 and 0.023, respectively when the same window size (11) and the same number of output layer neuron (1) was used. Next, the four criteria were increased by 0.03, 0.006, 0.018 and 0.013, respectively by increasing the window size from 11 to 51 when the same negative samples (PDB+DisProt) and the same number of output layer neuron (1) was used. Last, the case that both the window size and the number of output layer neurons are 91 increased four criteria by 0.025, 0.004, 0.016 and 0.004, respectively as compared with the case that the window size is 51 and the number of output layer neuron is 1, despite the use of the same negative samples (PDB+DisProt). In total, the last case (91, 91, PDB+DisProt, called PredIDR3 (more exactly PredIDR3_BigMCC)) gained a considerably big improvement (increment: 0.098, 0.016, 0.042 and 0.040) as compared with the start case (11, 1, PDB).

**Table 5.** Performances in major upgrade steps.

| Size of sliding window | The number of neurons in the last fully connected layer | Source of negative samples | MCC | AUC_ROC | AUC_PR | F<sub>max</sub> |
|---|---|---|---|---|---|---|
| 11 | 1 | PDB | 0.692 | 0.937 | 0.883 | 0.813 |
| 11 | 1 | PDB + DisProt | 0.735 | 0.943 | 0.891 | 0.836 |
| 51 | 1 | PDB + DisProt | 0.765 | 0.949 | 0.909 | 0.849 |
| 91 | 91 | PDB + DisProt | 0.790 | 0.953 | 0.925 | 0.853 |

Considering that the start case is very similar to PredIDR2 in aspect of major elements of the methods, the above increment of PredIDR3_BigMCC over the start case can be said to be the increment of PredIDR3 over PredIDR2. Briefly speaking, the both cases: the start one and PredIDR2 have more similarities than differences. Both of them have one neuron in the last fully connected layer, extracted negative samples from PDB database alone and positives from PDB and DisProt databases. They are a little different in the window sizes: 11 in the start case and 15 in the PredIDR2. Indeed, the start case and PredIDR2 are very similar in their performances as you can see from Table 5 and 7.

### 3.4 Comparison of two methods of PredIDR3 series

As mentioned in Method 2.5, we proposed two methods of PredIDR3 series according to our two purposes: PredIDR3_BigMCC and PredIDR3_Weaker. Table 6 shows the detailed comparison of PredIDR3_BigMCC and PredIDR3_Weaker.

**Table 6.** Comparison of two methods of PredIDR3 series for CAID3-Disorder-PDB dataset.

| Methods | TP | FP | TN | FN | Total residues | FPR, % | MCC | AUC_ROC | AUC_PR | F<sub>max</sub> |
|---|---|---|---|---|---|---|---|---|---|---|
| PredIDR3_BigMCC | 25,253 | 2,680 | 65,158 | 6,148 | 99,239 | 3.95 | 0.79 | 0.953 | 0.925 | 0.853 |
| PredIDR3-Weaker | 24,041 | 1,605 | 66,233 | 7,360 | 99,239 | 2.37 | 0.788 | 0.953 | 0.926 | 0.852 |

Note: TP, FP, TN and FN indicate true positives, false positives, true negatives and false negatives, respectively and FPR indicates false positive rate (=100×FP/(TN+FP))

**Table 7.** Comparison of CAID3 methods and PredIDR3 series for CAID3-Disorder-PDB dataset.

| Rank | Methods | MCC | AUC_ROC | AUC_PR | F<sub>max</sub> | DC_mae |
|---|---|---|---|---|---|---|
| 1 | PUNCH2<sup>*</sup> | 0.799 | 0.955 | 0.929 | 0.859 | 7.025 |
| 2 | **PredIDR3_BigMCC** | **0.79** | **0.953** | **0.925** | **0.853** | **5.896** |
| **3** | **PredIDR3-Weaker** | **0.788** | **0.953** | **0.926** | **0.852** | **6.135** |
| 4 | PUNCH2-Light<sup>*</sup> | 0.792 | 0.952 | 0.926 | 0.855 | 7.192 |
| 5 | AlphaFold-rsa | 0.783 | 0.95 | 0.921 | 0.858 | 6.207 |
| 6 | SPOT-Disorder2 | 0.761 | 0.949 | 0.92 | 0.839 | 7.06 |
| 7 | AlphaFold3-rsa | 0.786 | 0.948 | 0.913 | 0.855 | 6.489 |
| 8 | LMDisorder<sup>*</sup> | 0.73 | 0.938 | 0.899 | 0.825 | 6.912 |
| 9 | ESMDisPred-2PDB* | 0.506 | 0.937 | 0.894 | 0.837 | 14.855 |
| **10** | **PredIDR2-Seq-Art** | **0.697** | **0.936** | **0.892** | **0.808** | **7.798** |
| **11** | **PredIDR2-Prof-Art** | **0.689** | **0.936** | **0.885** | **0.801** | **7.934** |
| **12** | **PredIDR2-Prof-Rnd** | **0.683** | **0.934** | **0.884** | **0.808** | **7.712** |
| 13 | AlphaFold-pLDDT | 0.669 | 0.934 | 0.88 | 0.823 | 14.991 |
| 14 | AlphaFold3-pLDDT | 0.653 | 0.932 | 0.895 | 0.822 | 15.92 |
| **15** | **PredIDR2-Seq-Rnd** | **0.672** | **0.932** | **0.88** | **0.798** | **8.415** |
| 16 | Metapredict-v3 | 0.759 | 0.929 | 0.902 | 0.828 | 7.075 |
| 17 | IDP-Fusion | 0.736 | 0.929 | 0.882 | 0.817 | 6.397 |
| 18 | UdonPred-combined<sup>*</sup> | 0.701 | 0.929 | 0.857 | 0.825 | 6.66 |
| 19 | DisorderUnetLM<sup>*</sup> | 0.6 | 0.926 | 0.869 | 0.796 | 9.093 |
| 20 | SETH-0 | 0.741 | 0.926 | 0.902 | 0.837 | 9.361 |
| 21 | AIUPred-2-disorder | 0.717 | 0.925 | 0.889 | 0.814 | 7.366 |
| 22 | SPOT-Disorder | 0.713 | 0.925 | 0.869 | 0.803 | 7.611 |
| **23** | **PredIDR-long** | **0.665** | **0.924** | **0.871** | **0.778** | **9.015** |
| 24 | DeepIDP-2L | 0.694 | 0.923 | 0.867 | 0.798 | 7.909 |
| 25 | ESMDisPred-2<sup>*</sup> | 0.529 | 0.922 | 0.87 | 0.801 | 12.944 |
| 26 | DisoFLAG-IDR<sup>*</sup> | 0.634 | 0.92 | 0.864 | 0.783 | 9.225 |
| 27 | ESMDisPred-1<sup>*</sup> | 0.535 | 0.92 | 0.865 | 0.798 | 13.063 |
| 28 | DisoPred | 0.686 | 0.92 | 0.866 | 0.789 | 8.422 |
| 29 | rawMSA | 0.671 | 0.919 | 0.865 | 0.773 | 8.653 |
| **30** | **PredIDR-short** | **0.652** | **0.919** | **0.862** | **0.771** | **9.322** |
| 31 | Metapredict-v2 | 0.723 | 0.915 | 0.875 | 0.804 | 7.507 |
| 32 | AUCpred-profile | 0.7 | 0.918 | 0.866 | 0.79 | 8.945 |

Note: our methods are in bold. The symbol “\*” indicates methods that employ PLM.

As you can see from Table 6, the performances of two methods are very similar in terms of MCC, AUC_ROC, AUC_PR and F_max_, the main criteria employed in this paper. However, the numbers of true positives and false negatives are strongly different in two methods: the numbers of true positives (25,253) and false negatives (2,680) in PredIDR3_BigMCC are bigger than the corresponding numbers (24,041 and 1,605) of PredIDR3_Weaker. In particular, the number of false positives (1,605) of PredIDR3_Weaker is about 0.6 times less than the one (2,680) of PredIDR3_BigMCC, with FPR of the former being 0.6 times smaller than the latter. It is well consistent with what we wanted: the PredIDR3_Weaker was designed for the purpose of big MCC and small false positives. So, someone who wants an IDR prediction method with little false positives is recommended to choose PredIDR3_Weaker. In contrast, PredIDR3_BigMCC will be suitable for a user who wants a IDR predictor with big MCC and more true positives.

### 3.5 Comparison with our previous versions

We compared PredIDR3 series with our previous versions for the CAID3-Disorder-PDB dataset (Fig. 3 and 4). For a convenience, the best methods in each version were compared: PredIDR-long (PredIDR), PredIDR2-Seq-Art (PredIDR2) and PredIDR3_BigMCC (PredIDR3). Fig. 3 shows comparison of PredIDR3 with our previous versions for CAID3-Disorder-PDB dataset in terms of MCC, AUC_ROC, AUC_PR, F_max_ and DC_mae, and Fig. 4 shows plots between the predicted (by our three versions) and real disorder contents for 319 proteins of CAID3-Disorder-PDB dataset.

**Fig. 3.**
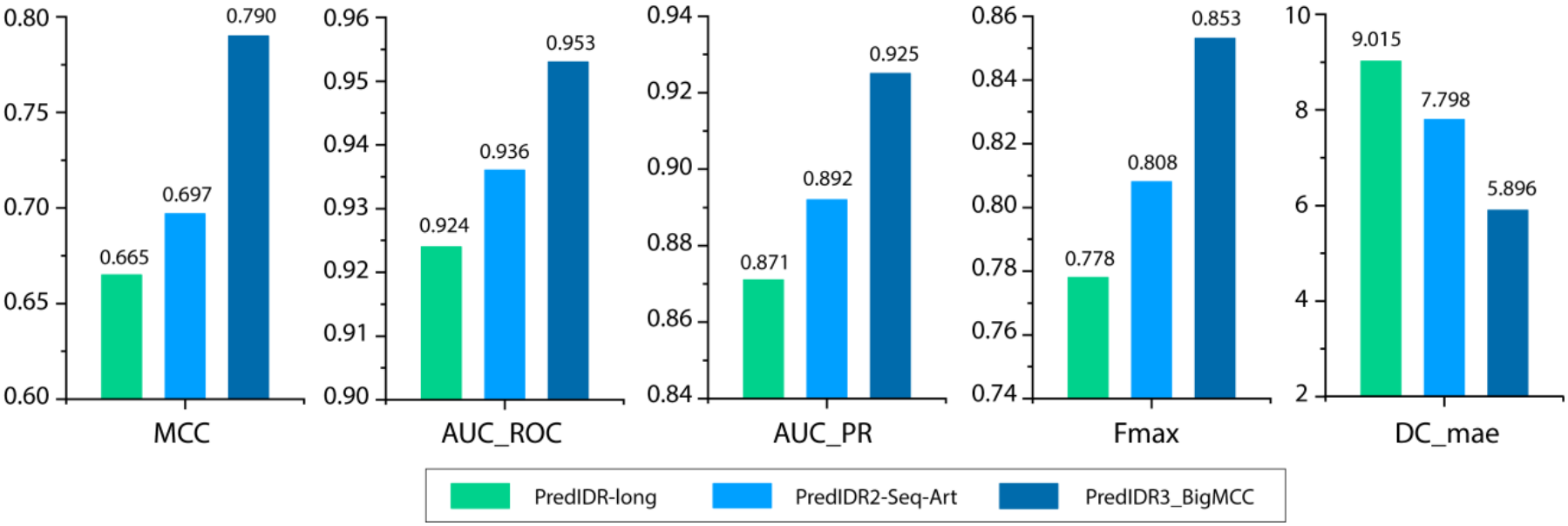
Comparison of PredIDR3 with our previous versions for CAID3-Disorder-PDB dataset

**Fig. 4.**
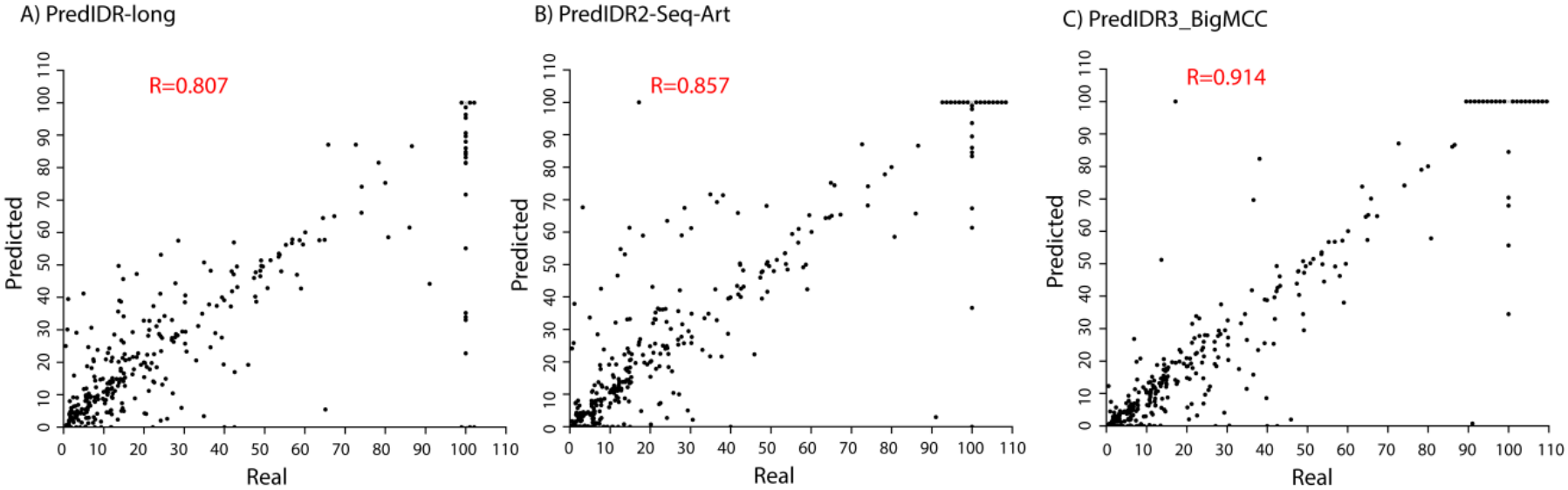
Plots between the predicted (by our three versions) and real disorder contents for 319 proteins of CAID3-Disorder-PDB dataset. One circle corresponds to one protein. The number of horizontal circles around symbol “cross” indicate that the same number of circles are at the “cross” position.

As you can see in Fig. 3 and 4, remarkable improvements are observed in every updation of the versions.

PredIDR2 performs better than PredIDR in all criteria. The differences in MCC, AUC_ROC, AUC_PR, F_max_, DC_mae and Pearson correlation coefficient are 0.032, 0.012, 0.021, 0.030, 1.217 and 0.05, respectively between PredIDR2-Seq-Art (the best of PredIDR2 series) and PredIDR-long (the best of PredIDR series). The reason why PredIDR2 performs better than PredIDR was discussed in previous work^34^. To be brief, a new convolutional neural network was introduced to train PredIDR2 and both PDB and DisProt data were employed to make the positive samples of training set in PredIDR2 unlike PredIDR in which only PDB data were used for making training set, resulting in the better performance of PredIDR2 over PredIDR.

What we would like to emphasize from the comparison of three versions is that the updation of PredIDR3 over PredIDR2 is more remarkable than the one of PredIDR2 over PredIDR. That is, the differences in all criteria between PredIDR3_BigMCC (the best of PredIDR3 series) and PredIDR2-Seq-Art are 0.093, 0.017, 0.033, 0.045, 1.902 and 0.057, respectively, which are larger than the corresponding differences (0.032, 0.012, 0.021, 0.030, 1.217 and 0.05, respectively) between PredIDR2-Seq-Art and PredIDR-long.

Let us discuss how such a remarkable updation was achieved between version 2 and 3.

The first reason is thought to be attributed to the extraction of the negative samples from DisProt as well as PDB database (Table 3 and Table 5). Indeed, the negative samples of training set were extracted only from the structured regions of PDB database in our previous versions^33,34^ while the new version PredIDR3 took the negative samples from the non-IDRs of both PDB and DisProt databases. As you can see in Tables 3 and 5, the MCC, AUC_ROC, AUC_PR and F_max_ are increased by 0.043, 0.006, 0.008 and 0.023, respectively when the haves of the negative samples were extracted from PDB and DisProt, respectively (the fourth case (50:50) of Table 3 or the second case (11, 1, PDB+DisProt) of Table 5) as compared with the case in which the negatives were taken only from PDB database alone (the first case (100:0) of Table 3 or the first case (11, 1, PDB) of Table 5).

The next reason why PredIDR3 performs remarkably better than PredIDR2 is thought to be attributed to the introduction of the new output-encoding scheme in PredIDR3 (Tables 4-5). Unlike the traditional output-encoding scheme in which only one number to indicate the state of the central residue is used as an output corresponding to sliding window, the new output-encoding scheme use a vector indicating the states of all residues in the sliding window as an output corresponding to the sliding window. So, only one neuron is in the last fully connected layer in the traditional output-encoding scheme, but the same number of neurons as the size of sliding window are in the last fully connected layer in the newly proposed scheme, which makes it possible to use the large sliding window (size=91) with much information on central residue as well as to process the much information very efficiently. Indeed, the MCC, AUC_ROC, AUC_PR and F_max_ were largely increased by 0.055, 0.01, 0.034 and 0.017, respectively when the new output-encoding scheme was used (the fourth case (91, 91, PDB+DisProt) of Table 5) as compared with when the traditional one with small sliding window was employed (the second case (11, 1, PDB+DisProt) of Table 5).

It is thought that the output-encoding scheme proposed in this work was conceived for the first time in sliding window-based predictions.

### 3.6 Comparison of PredIDR3 with CAID3 methods

We compared PredIDR3 series with top 30 ranking methods of CAID3 for CAID3-Disorder-PDB dataset (Table 7). 69 intrinsic disorder prediction methods were examined in CAID3^26^ experiment and the top 30 ranking methods were selected based on AUC_ROC values. Interactive figures with the curves for all methods of CAID3 are also available in the CAID Website (https://caid.idpcentral.org/challenge/results).

As you can see in Table 7, PredIDR3_BigMCC takes the third, second, third, fifth and first places of all 32 methods and PredIDR3_Weaker ranks the fourth, second, second, sixth and second in terms of MCC, AUC, PR, F_max_ and DC_mae, respectively, for CAID3-Disorder-PDB dataset, demonstrating that PredIDR3 is one of the top-performing methods for prediction of protein intrinsic disorder.

It is common that the size of sliding window is not large and one number to describe the state of a central residue is used as an output in the traditional sliding window-based methods^32-36^. So, they consider only the dependence between local residues, and do not utilize interdependence between distant residues.

In this study, we also proposed a sliding window-based method, but the scheme is not equal to the traditional one. That is, we used a vector indicating the states of all residues of the sliding window as an output corresponding to the window. The architecture of the convolutional neural network was designed to allow this scheme: the same number of neurons as the size of sliding window are in the last fully connected layer, which makes it possible to use the large sliding window (size=91) with much information on central residue as well as to process the much information very efficiently. We think that our new version will be able to consider interdependence between distant residues as well as the dependence between local residues by utilizing large sliding window of size 91. This new output-encoding scheme leads to the remarkably better performance of PredIDR3 over PredIDR2 which employed the traditional output-encoding scheme.

According to CAID3 assessors^26^, the Protein Language Model (PLM)-based methods has significantly increased in CAID3 compared to CAID2, many of which topped the rankings. As you can see from Table 7, PredIDR3 series achieved the similar or better performance than other PLM-based methods (labeled as “*”) although they didn’t employ the information from PLM. It is expected that the application of PLM to our research will lead to a better result in the future.

## 4. Conclusion

In this paper, we developed PredIDR3 series, an updated version of PredIDR2 tested in CAID3 for prediction of protein intrinsic disorder. The PredIDR3 series include two methods: PredIDR3_BigMCC and PredIDR3_Weaker according to the criteria to be used for selecting ten top-performing networks for ensemble. They have very similar performances in terms of MCC, AUC_ROC, AUC_PR and F_max_, but the PredIDR3_Weaker obviously reduces false positives as compared with the PredIDR3_BigMCC (Table 6).

PredIDR3 has remarkably better performance than our previous versions: PredIDR and PredIDR2 in all criteria measured (Fig. 3 and Fig. 4).

The better performance of PredIDR3 series over PredIDR2 seems to be attributed to the following two reasons. First, unlike the previous version PredIDR2 where the negative samples of training set were taken only from PDB database, the new version PredIDR3 extracted the negative samples from the non-IDRs of both PDB and DisProt database, which results in the considerable performance improvement (Tables 3 and 5). Next, the previous version used the traditional output-encoding scheme where only one number to indicate the state of the central residue is used as an output corresponding to sliding window whereas the new version introduced a new output-encoding scheme in which a vector indicating the states of all residues in the sliding window as an output corresponding to sliding window. So, only one neuron is in the last fully connected layer in the traditional output-encoding scheme, but the same number of neurons as the size of sliding window are in the last fully connected layer in the newly proposed scheme. The use of many neurons in output layer makes it possible to utilize the large sliding window (size=91) with much information on central residue as well as to process much information from such the large window very efficiently, which leads to the better performance of PredIDR3 over PredIDR2 (Tables 4-5).

In addition, the new version is different from the previous one in obtaining input features for neural network. That is, both of them use sequence profile as an input feature, but it was produced by ourselves from multiple sequence alignment obtained through PSI-BLAST search against the UniRef50 sequence database in the previous version while the new version just uses sequence profile that SCRATCH1.2 provides.

The comparison of PredIDR3 with CAID3 methods demonstrates that PredIDR3 belongs to the top-performing methods for prediction of protein intrinsic disorder, especially for inferring disorder contents of protein sequences (Table 7).

PredIDR3 can be freely used through the CAID Prediction Portal available at https://caid.idpcentral.org/portal or downloaded as a Singularity container from https://biocomputingup.it/shared/caid-predictors/.

## References

1. Jumper J., Evans R., Pritzel A., Green T., Figurnov M., Ronneberger O., Tunyasuvunakool K., Bates R., Žídek A., Potapenko A. et al. Highly accurate protein structure prediction with AlphaFold. Nature. 2021; 596:583–589.

2. Porta-Pardo E., Ruiz-Serra V., Valentini S., Valencia A. The structural coverage of the human proteome before and after AlphaFold. PLoS Comput. Biol. 2022; 18: e1009818.

3. Tompa, P. & Fersht, A. Structure and Function of Intrinsically Disordered Proteins (CRC Press, 2009).

4. Maria Cristina Aspromonte, Maria Victoria Nugnes, Federica Quaglia, Adel Bouharoua, DisProt Consortium, Silvio C E Tosatto, Damiano Piovesan, DisProt in 2024: improving function annotation of intrinsically disordered proteins, Nucleic Acids Research, Volume 52, Issue D1, 5 January 2024, Pages D434–D441.

5. Dunker, A. K., Bondos, S. E., Huang, F. & Oldfield, C. J. Intrinsically disordered proteins and multicellular organisms. Semin. Cell Dev. Biol. 37, 44–55 (2015).

6. Wright, P. E. & Dyson, H. J. Intrinsically disordered proteins in cellular signalling and regulation. Nat. Rev. Mol. Cell Biol. 16, 18–29 (2015).

7. Ward, J. J., Sodhi, J. S., McGuffin, L. J., Buxton, B. F. & Jones, D. T. Prediction and functional analysis of native disorder in proteins from the three kingdoms of life. J. Mol. Biol. 337, 635–645 (2004).

8. Melo, A. M. et al. A functional role for intrinsic disorder in the tau–tubulin complex. Proc. Natl Acad. Sci. USA 113, 14336–14341 (2016).

9. Dev, K. K., Hofele, K., Barbieri, S., Buchman, V. L. & van der Putten, H. Part II: alphasynuclein and its molecular pathophysiological role in neurodegenerative disease. Neuropharmacology 45, 14–44 (2003).

10. Iakoucheva, L. M., Brown, C. J., Lawson, J. D., Obradović, Z. & Dunker, A. K. Intrinsic disorder in cell-signaling and cancer-associated proteins. J. Mol. Biol. 323, 573–584 (2002).

11. Cheng, Y. et al. Rational drug design via intrinsically disordered protein. Trends Biotechnol. 24, 435–442 (2006).

12. Uversky, V. N. Intrinsically disordered proteins and novel strategies for drug discovery. Expert Opin. Drug Discov. 7, 475–488 (2012).

13. Cozzetto, D. & Jones, D. T. The contribution of intrinsic disorder prediction to the elucidation of protein function. Curr. Opin. Struct. Biol. 23, 467–472 (2013).

14. Liu, Y., Wang, X. & Liu, B. A comprehensive review and comparison of existing computational methods for intrinsically disordered protein and region prediction. Brief. Bioinform. 20, 330–346 (2019).

15. Katuwawala, A., Ghadermarzi, S. & Kurgan, L. In Progress in Molecular Biology and Translational Science. Vol. 166 (ed. Uversky, V. N.) 341–369 (Academic Press, 2019).

16. Meng, F., Uversky, V. N. & Kurgan, L. Comprehensive review of methods for prediction of intrinsic disorder and its molecular functions. Cell Mol. Life Sci. 74, 3069–3090 (2017).

17. Wang, C., Uversky, V. N. & Kurgan, L. Disordered nucleiome: abundance of intrinsic disorder in the DNA- and RNA-binding proteins in 1121 species from Eukaryota, Bacteria and Archaea. Proteomics 16, 1486–1498 (2016).

18. Hu, G., Wang, K., Song, J., Uversky, V. N. & Kurgan, L. Taxonomic landscape of the dark proteomes: whole-proteome scale interplay between structural darkness, intrinsic disorder, and crystallization propensity. Proteomics 18, e1800243, (2018).

19. Zhao, B., Katuwawala, A., Uversky, V. N. & Kurgan, L. IDPology of the living cell: intrinsic disorder in the subcellular compartments of the human cell. Cell Mol. Life Sci. 10.1007/s00018-020-03654-0 (2020).

20. Giri, R. et al. Understanding COVID-19 via comparative analysis of dark proteomes of SARS-CoV-2, human SARS and bat SARS-like coronaviruses. Cell Mol. Life Sci. 10.1007/s00018-020-03603-x (2020).

21. Ward, J. J., Sodhi, J. S., McGuffin, L. J., Buxton, B. F. & Jones, D. T. Prediction and functional analysis of native disorder in proteins from the three kingdoms of life. J. Mol. Biol. 337, 635–645 (2004).

22. Melamud, E. & Moult, J. Evaluation of disorder predictions in CASP5. Proteins 53(Suppl 6), 561–565 (2003).

23. Monastyrskyy, B., Kryshtafovych, A., Moult, J., Tramontano, A. & Fidelis, K. Assessment of protein disorder region predictions in CASP10. Proteins 82 (Suppl 2), 127–137 (2014).

24. M. Necci, D. Piovesan, and S. C. E. Tosatto, Critical Assessment of Protein Intrinsic Disorder Prediction, Nature Methods 18 (2021): 472–481.

25. A. D. Conte, M. Mehdiabadi, A. Bouhraoua, A. Miguel Monzon, S. C. E. Tosatto, and D. Piovesan, “Critical Assessment of Protein Intrinsic Disorder Prediction (CAID) - Results of Round 2,” Proteins: Structure, Function, and Bioinformatics 91 (2023): 1925–1934.

26. Mahta Mehdiabadi, Alessio Del Conte, Maria Victoria Nugnes, Maria Cristina Aspromonte, Silvio C. E. Tosatto, Damiano Piovesan, Critical Assessment of Protein Intrinsic Disorder Round 3 - Predicting Disorder in the Era of Protein Language Models, Proteins: Structure, Function, and Bioinformatics, 2025; 0:1–11,10.1002/prot.70045.

27. Alessio Del Conte, Adel Bouhraoua, Mahta Mehdiabadi, Damiano Clementel, Alexander Miguel Monzon, CAID predictors, Silvio C E Tosatto, CAID prediction portal: a comprehensive servic for predicting intrinsic disorder and binding regions in proteins. Nucleic Acids Research, 2023, Volume 51, Issue W1, Pages w62–w69.

28. Z. Dosztányi, V. Csizmók, P. Tompa, and I. Simon, “The Pairwise Energy Content Estimated From A mino Acid Composition Discriminates Between Folded and Intrinsically Unstructured Proteins,” Journal of Molecular Biology 347 (2005): 827–839.

29. B. Mészáros, I. Simon, and Z. Dosztányi, “Prediction of Protein Binding Regions in Disordered Proteins,” PLoS Computational Biology 5 (2009): e1000376.

30. D. Ilzhöfer, M. Heinzinger, and B. Rost, “SETH Predicts Nuances of Residue Disorder From Protein Embeddings,” Frontiers in Bioinformatics 2 (2022): 101959 7.

31. K. Wang, G. Hu, S. Basu, and L. Kurgan, “flDPnn2: Accurate and Fast Predictor of Intrinsic Disorder in Proteins,” Journal of Molecular Biology 436 (2024): 168605.

32. Hu, G.; Katuwawala, A.;Wang, K.;Wu, Z.; Ghadermarzi, S.; Gao, J.; Kurgan, L. flDPnn: Accurate intrinsic disorder prediction with putative propensities of disorder functions. Nat. Commun. 2021, 12, 4438.

33. Kun-Sop Han, et al., PredIDR: Accurate prediction of protein intrinsic disorder regions using deep convolutional neural network, International Journal of Biological Macromolecules, 284(2025), 137665, 1–8.

34. Kun-Sop Han, et al., PredIDR2: Improving accuracy of protein intrinsic disorder prediction by updating deep convolutional neural network and supplementing DisProt data, International Journal of Biological Macromolecule, Volume 306, 2025, 141801, 1–12.

35. Galzitskaya, O.V.; Garbuzynskiy, S.O.; Lobanov, M.Y. FoldUnfold: Web server for the prediction of disordered regions in protein chain. Bioinformatics 2006, 22, 2948–2949. [PubMed].

36. Meng, F.; Kurgan, L. DFLpred: High-throughput prediction of disordered flexible linker regions in protein sequences. Bioinformatics 2016, 32, i341–i350.

37. Berman H, Westbrook J, Feng Z, Gilliland G, Bhat T, Weissig H, Shindyalov I, Bourne P. The protein data bank. Nucleic Acids Res. 2000; 28:235–42.

38. Huang, Y., Niu, B., Gao, Y., Fu, L. & Li, W. CD-HIT Suite: a web server for clustering and comparing biological sequences. Bioinformatics 26, 680–682 (2010).

39. Magnan CN, Baldi P. SSpro/ACCpro 5: almost perfect prediction of protein secondary structure and relative solvent accessibility using profiles, machine learning and structural similarity. Bioinformatics. 2014;30(18):2592–7.

40. Kingma DP, Ba J. Adam: a method for stochastic optimization. arXiv 2014;1412.6980.

